# Eggs surviving heat stress carry developmental costs in an insect facing near-lethal microclimates

**DOI:** 10.64898/2026.12.22.776068

**Authors:** Edward Page, Teresa Perigot Ortillés, Loke von Schmalensee, Jana O. Weigel, Veronika Mrazek, Camille Parmesan, Michael C. Singer, David Berger, Gabriela Montejo-Kovacevich

## Abstract

1. Immobile life stages, such as eggs, may be particularly vulnerable to extreme heat as they cannot respond behaviourally. Embryos that survive heat must recover from the resulting thermal injury, at costs that are poorly understood. If such recovery slows development, heat could prolong the egg stage and thus risk exposure to further heat, creating a potentially lethal feedback loop. Here, we quantified how heat injury accumulates, at what doses embryos die, and the costs incurred by those that survive in the North American butterfly *Euphydryas editha*.
2. Eggs of Edith’s checkerspot are often laid close to the ground, where temperatures can exceed 50 °C. We exposed over 4,500 eggs from wild-caught females of three Sierra Nevada populations to 44–52 °C for 1–3 h. We recorded hatching, embryonic development time and larval mass, and modelled survival with a Bayesian thermal injury accumulation framework.
3. Survival collapsed within a narrow window of dose in all populations, with a 1 h exposure killing half of eggs at 46.3–47.3 °C and almost all at 49 °C. Most eggs killed at 46–49 °C continued to develop before failing to hatch, whereas those exposed to 50.5 °C or above stopped developing soon after. Survivors took 23% longer to hatch than unheated controls, a delay that far exceeded the exposure itself and increased with temperature; and developmental delays persisted into the larval stage.
4. The developmental delay is consistent with a trade-off between recovery from heat injury and development rate. Its cost is likely to be greater in the field, where shaded air near the ground at one site exceeded 30 °C for a median of 7.5 h per day and rapidly fell to 11 °C at night, leaving few hours at temperatures likely to allow recovery.
5. Sublethal heat therefore carries developmental costs that lethal limits alone do not capture. In the field, such delays could keep eggs longer in microhabitats that already approach their lethal limits, compounding the risk. Forecasts based on lethal limits alone are thus likely to underestimate the impact of warming on immobile life stages.

## Introduction

Rising temperatures are moving species closer to their thermal limits all around the world (Jørgensen et al. 2022). Assessments of thermal vulnerability are often based on lethal thresholds (Holzmann et al. 2026), although sublethal exposure and subsequent repair can also impose substantial fitness costs (Ma et al. 2021). Lethal limits alone may therefore underestimate the consequences of warming, particularly for immobile life stages such as eggs.

In species without parental care, the thermal environment of eggs is fixed by the mother’s choice of oviposition site (Ma et al. 2021). Unlike mobile life stages, eggs can neither escape thermal extremes behaviourally nor mount extensive physiological stress responses (Dahlke et al. 2020; Abarca et al. 2024). Because the earliest embryonic stages cannot produce heat shock proteins of their own (Graziosi et al. 1980; Welte et al. 1993), much of their protection is provided by the mother. She forms the chorion (the eggshell), which limits water loss (Halbritter 2020), she determines the egg size, and she provisions the egg with the mRNAs and proteins that protect it before its own stress responses switch on (Brent L. Lockwood et al. 2017; Mikucki et al. 2024). Embryonic heat tolerance is also often genetically decoupled from adult tolerance (Borda et al. 2021; Freda et al. 2017; B. L. Lockwood et al. 2018; Dierks et al. 2012), and so may be difficult to infer from other life stages.

How much heat an embryo survives depends on both the temperature and the duration of the exposure, because heat injury often accumulates over time at a rate that rises exponentially with temperature (Rezende et al. 2014; Jørgensen et al. 2019, 2021; Ørsted et al. 2022). Heat tolerance is therefore better described by a rate of injury accumulation than by a single lethal temperature; yet this approach has rarely been applied to embryos (Hall and Sun 2021; but see Vasudeva et al. 2026). Embryos given a lethal dose may also continue to develop before failing, so it is often unclear when they die, or whether embryos that are still repairing are more vulnerable to further heat.

Heat stress can also harm embryos without killing them. Survivors of sublethal heat stress may take longer to develop (Schow-Madsen et al. 2025), but few examples exist where the time to hatch has been measured in acutely heat-stressed eggs. In the hawkmoth *M. sexta*, high temperatures lengthened egg development (Potter et al. 2011), whereas in the diamondback moth, *Plutella xylostella*, heat stress only paused development for the duration of the exposure (Xing et al. 2014). Such delays may reflect a trade-off between recovering from heat injury and developing as usual (Ørsted et al. 2026), and could in nature lead to an understudied feedback loop, where prolonged development increases the risk of further exposure to extreme temperatures (Figure 1C). Costs incurred as embryos may also persist after hatching. Heat stress early in life can reduce adult size and fertility (Klockmann et al. 2017; Walsh et al. 2019; Sales et al. 2021), but its effects on growth have received less attention. In *M. sexta*, larvae from heat-treated eggs grew more slowly but recovered before pupation (Potter et al. 2011). Whether embryos delayed by heat go on to grow more slowly as larvae, and whether they catch up later in larval development, remains generally unknown.

**Figure 1.**
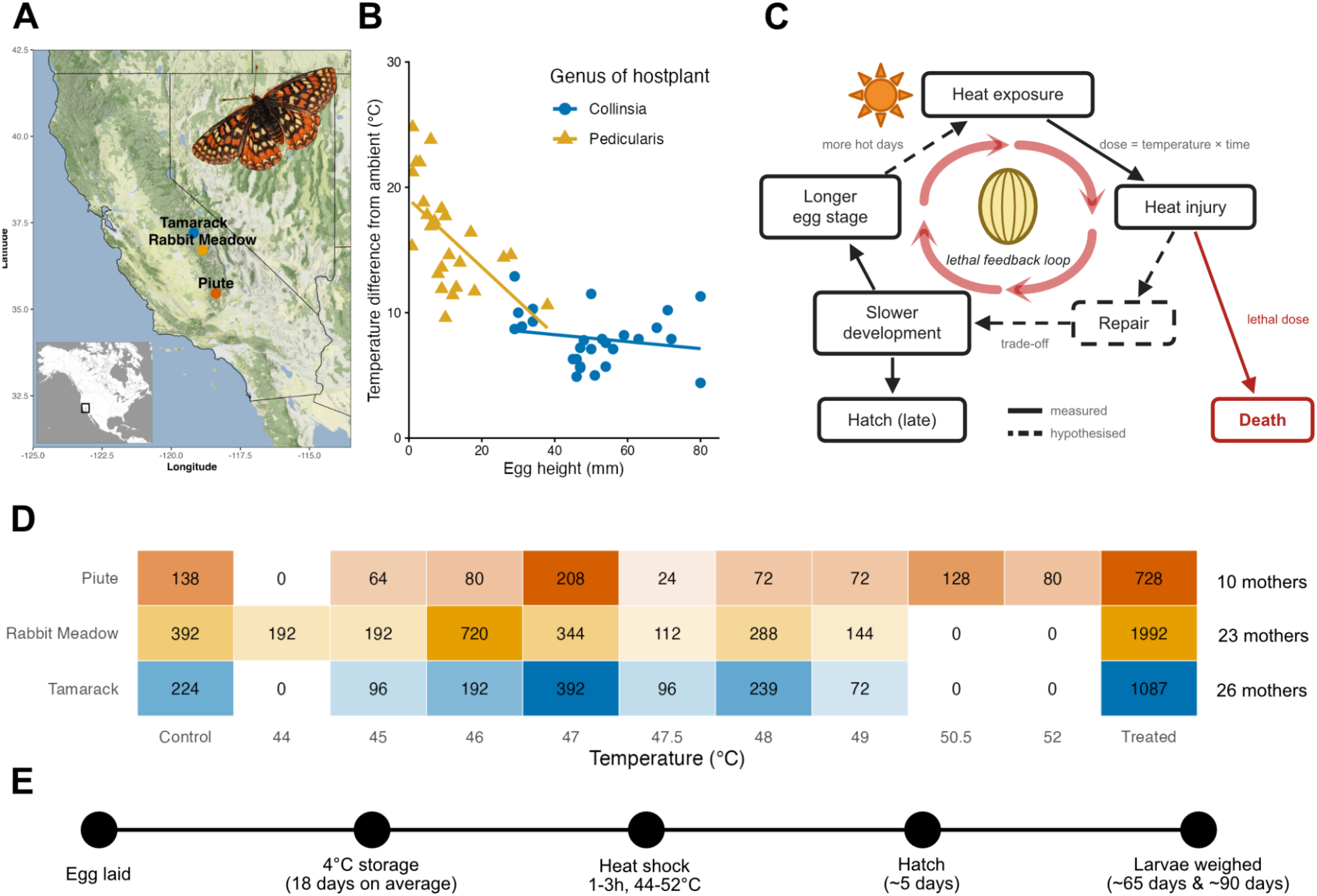
(A) The field sites sampled in this study. An *E. editha* adult is shown inset. (B) The relationship between egg height and microclimatic temperature (relative to ambient air temperature) is shown for the two primary host plants used by these populations, *P. semibarbata* and *C. torreyi*, using data digitised from Bennett et al. (2014). (C) A schematic diagram showing the potential “deadly feedback loop” that can be imposed when heat stress induces developmental delays in insect eggs. (D) The number of eggs tested for each treatment and population. (E) Schematic timeline of the experimental protocol.

Edith’s checkerspot butterfly, *Euphydryas editha*, offers a rare opportunity to study these costs, because many populations naturally lay their eggs where they experience extreme heat. The species forms a mosaic of “host plant ecotypes”, each adapted to a specific host through suites of heritable traits, such as oviposition height (McBride and Singer 2010; Mrazek et al. 2026). On the dry granite slopes where the species occurs, the soil heats quickly, so eggs laid low in the plant are exposed to much higher temperatures. Clutches near the ground can exceed 40 °C when air temperatures are around 20 °C (Bennett et al. 2015; Figure 1B). We studied three populations in the Sierra Nevada at similar elevations (2308–2499 m) that differ in oviposition height. At Tamarack, females lay eggs relatively high on *Collinsia torreyi*, whereas at Piute and Rabbit Meadow they lay within 10 mm of the ground on *Pedicularis semibarbata* (where clutches often reached 38–40 °C; (Bennett et al. 2015). In both of these populations females have recently evolved to lay eggs higher on the plant, possibly in response to climate change (Singer & Parmesan, in review). Eggs of *E. editha* therefore already experience extreme heat in the field, making the species a natural system in which to ask how close embryos are to their thermal limits, and what surviving such heat costs them.

Here, we exposed more than 4,500 *E. editha* eggs from three populations to 44–52 °C for 1– 3 h, and analysed survival with a thermal injury accumulation framework that separates baseline viability from the rate at which heat injury accumulates. We asked:

- **(i) Lethal effects:** How quickly and at what temperatures does heat injury accumulate in embryos, and does this differ among populations? Do embryos that fail to hatch die immediately at exposure, or do they continue to develop before failing?
- **(ii) Sublethal effects:** Do embryos that survive heat show an increase in development time that exceeds the total time of heat exposure, increasing the risk of further heat exposure (Figure 1C), and does this delay scale with heat dose? Do these costs continue into the larval stage?

## Methods

### Fieldwork and egg collection

Mated females were collected by hand net at Piute Mountain (Piute), Tamarack Ridge (Tamarack) and Rabbit Meadow between 13 and 20 May 2026 and kept in plastic pots with a cutting of their host plant (*Pedicularis semibarbata* for Piute and Rabbit Meadow, *Collinsia torreyi* for Tamarack), on which they readily laid. They were fed sugar water daily. Eggs were laid between 13th and 23th May 2026, collected daily and stored in microtubes at 0-4 °C until used for experiments (Figure 1E, median= 18 days in the cold). Eggs laid in a pot on the same day were treated as one clutch, and the mother, clutch number (1st, 2nd etc) and laying date were recorded. Upon removal from the fridge, each clutch was weighed and its eggs counted to calculate mean egg mass per clutch.

### Thermal tolerance assays

Heat treatments were applied in BIOER Life Touch thermocyclers to eggs placed individually in capped 8-well PCR strips, each containing up to eight eggs from the same mother and clutch and arranged in 96-well plate racks. Treatments were applied at the strip level. Eggs were removed from the 4 °C fridge 2 h before treatment to acclimatise to room temperature (Figure 1E). By then they had been stored for a median of 19 days (range 10–28). Cold storage effectively arrests embryonic development, and eggs stored for several weeks can still hatch once warmed (Appendix S1).

Treatment temperatures and durations were chosen from a pilot study in which clutches from Rabbit Meadow and Tamarack were exposed to a high temperature gradient (45–56 °C for 1 or 3 h) in a Bioer Life ECO thermocycler (Doniol-Valcroze et al. 2024); Appendix S2). For the main experiment, each clutch was split across several treatments (Figure S2), which were applied as fixed temperatures and durations per thermocycler run. Strips were exposed to 44–52 °C for 1, 2 or 3 h, with the thermocycler lid held at the treatment temperature, and then moved to 20 °C. Control strips were moved to 20 °C directly after acclimatisation. Treatments were assigned to maximise intermediate survival, which increases power to model injury accumulation (Figure 1D), and five PCR thermocyclers were run in parallel to complete the experiment within one week.

### Egg hatching and larval development

After treatment, eggs were checked twice daily for three weeks, and the number and identity of eggs hatched was recorded. Development stalls when eggs are stored in the fridge at 4°C (Appendix S1). We therefore recorded the time between removal from the fridge and hatching as the embryonic development time. Surviving larvae were transferred to *Penstemon* ‘Garnet’, a horticultural variety readily accepted by all populations. Larvae from the same population and treatment were sometimes combined on one plant because of space constraints. Larvae were counted and weighed about 65 days after hatching (range 60–70), when some had entered diapause, and again 25 days later, when all had. Eggs that failed to hatch were stored at 4 °C and later photographed under a stereomicroscope. Because *E. editha* eggs darken from yellow-green to dark brown as they develop, egg colour was used as a proxy for the developmental stage reached by each egg before dying.

### Data analysis

#### Data preparation

Hatching data (eggs tested and eggs hatched per treatment group) were reshaped to one row per egg, with survival encoded as 1/0 for binomial modelling. Mean egg mass was calculated per clutch, and this value assigned to each individual egg in the clutch. Temperature was centred on 44°C, and egg mass was mean-centred and scaled.

#### Controls and quality filtering

Unheated control eggs were used to estimate baseline viability for each population and to identify inviable clutches. Baseline survival averaged about 70% (Piute 83%, Rabbit Meadow 59%, Tamarack 76%), below the near-100% typical of reared and wild eggs (McBride and Singer 2010), plausibly due to the handling of the eggs when split into PCR strips. Clutches of at least 15 eggs with no hatchlings in controls or treatments were treated as infertile/inviable and removed from analyses. Nine smaller clutches (fewer than 15 eggs, six with fewer than five) in which no eggs hatched were retained, because baseline and treatment mortality could not be separated in them.

#### Injury accumulation framework Bayesian model

We modelled survival with an injury accumulation framework implemented using Bayesian methods in Stan via the R package brms (Bürkner 2021). As in thermal death time models (Rezende et al. 2014; Jørgensen et al. 2019, 2021; Ørsted et al. 2022), this framework assumes that heat injury accumulates additively over time, at a rate that increases exponentially with temperature. It further assumes that the inter-individual spread around this exponential injury rate curve follows a lognormal distribution. This makes heat stress comparable across exposure regimes and allows survival to also be modelled under fluctuating field temperatures, although injury repair may complicate such predictions (Arnold et al. 2025; Ørsted et al. 2026). The model separates two components for each population, baseline viability (the probability of survival in the absence of heat stress) and the rate of thermal injury accumulation, dictating additional heat mortality. This heat mortality is modelled following the injury accumulation rate framework, that is, as a function of both temperature (centred on 44 °C) and exposure time, with population-specific intercepts and slopes. Egg mass was not included, as it explained no variance in survival in an initial generalised linear mixed model (GLMM, Table S2.). Clutch, nested within mother identity, was included as a random intercept to account for non-independence of eggs from the same clutch and mother. Baseline viability was estimated within the full Bayesian model (i.e., jointly with injury accumulation rate) for each population (Piute 90%, Rabbit Meadow 62%, Tamarack 84%; Table S1), with mother-level variation around it, which a GLMM could not accommodate. The general patterns seen in the Bayesian model were also reproduced using the aforementioned standard GLMM, generalised linear mixed model presented in the Supplementary (Figure S3; Table S2; Appendix S3).

To estimate how consistently eggs from the same mother and clutch survived, we fitted a Bayesian generalised linear mixed model using the MCMCglmm package (Hadfield 2010) to the unheated controls and 1 h exposures at 46, 47 and 48 °C. Survival was modelled with a logit link, with temperature, population and their interaction as fixed effects. Mother (nested within population) and clutch (nested within mother) were included as random effects with unstructured covariance matrices across temperatures using the us() function, which allowed variance to differ between temperatures and estimated the covariance in survival between them. Repeatability at each temperature was calculated on the latent scale as the proportion of total variance attributable to mother, to clutch, and to both combined with residual variance fixed at 1 plus π²/3 for the logit link, and is reported as posterior medians with 95% HPD intervals.

#### Sublethal effects

The effect of heat treatment on embryonic development time was analysed using GLMMs. Gamma distribution with a log link was chosen due to a large right-skewed distribution of residuals. In an initial model, development time was fitted against treatment type (control vs treated eggs), population and egg mass (standardised as above). Development time was then fitted against temperature (centred on 44°C), population (with an interaction), exposure duration (encoded as a three-level factor, 1/2/3h) and egg mass (standardised as above). In both models, clutch and mother were included as nested random effects to account for non-independence of eggs from the same clutch/mother, and the bobyqa optimisation algorithm was used. Random-effect variances were summarised using the intraclass correlation coefficient (ICC) implemented using the “performance” package (Lüdecke et al. 2021), and pairwise population differences were calculated using estimated marginal means, implemented in the “emmeans” package (Lenth and Piaskowski 2017). To test whether heat-induced mortality selectively removed fast- or slow-developing families, we regressed per-mother survival at 47 °C for 1 h against the mean development time of that mother’s control eggs, centred on the population mean, weighting by the number of eggs tested. We used 47 °C for 1 h because it was the treatment with the most mothers represented and intermediate survival.

Two models were used to assess the effect of heat treatment on larval weight at diapause. As larval weights were recorded as a mean value per heat treatment, in both cases the number of larvae used to generate each mean mass value was used to weight the model. Larval mass was first fitted against whether the egg was heat-treated or control and the population, with an interaction. A second model, restricted to heat-treated larvae only, fitted larval weight as a function of temperature treatment (centred), exposure time (fitted as a factor) and population, including an interaction between population and temperature. Both models were fitted separately to larval mass measured at ∼65 days and at ∼90 days, once all larvae had reached diapause.

#### Dead egg colour analysis

Unhatched eggs were photographed individually under a stereomicroscope (n = 1,198). Three observers independently assigned each egg to one of five colour categories reflecting the developmental stage reached before death: green, yellow, orange, brown, or black (including partially emerged larvae) (Figure 3A). Eggs that one observer could not assign were scored as unclear, and these scores were excluded (n = 12). Scoring was done blind to treatment in a custom browser-based tool (https://github.com/montejo-kovacevich-lab/egg-colour-scorer). Categories were scored from 1 (green) to 5 (black), and each egg’s stage was the mean of the three scorers’ scores, which broadly agreed (Figure S4). We then summarised the mean developmental stage and the proportion of eggs in each category for each population in controls and after 1 h exposures (n = 1,029 eggs).

## Results

### Lethal effects

#### Egg survival collapses above 1h at 46 °C in all populations

Survival declined steeply once temperatures exceeded ∼45°C, with a narrow upper thermal limit shared by all populations (Figure 2A). All populations had high mortality after exposure to 48°C, and only 2 out of 535 eggs tested survived treatment with 49°C for one hour. No eggs survived treatment with temperatures higher than this, or longer exposure to 49°C. In the Bayesian injury accumulation model, the rate of thermal injury rose exponentially with temperature (Figure 2B), and time to 50% mortality fell by roughly 2-fold per 1°C increase (2.3× for Piute, 1.7× for Rabbit Meadow, 2.6x Tamarack; Figure 2B,C; Table S1). For a 1h exposure, the model predicted 50% mortality at 47.3°C, 46.3°C and 46.7°C, and 10% mortality at 46.8°C, 44.9°C and 46.0°C, for Piute, Rabbit Meadow and Tamarack respectively (Figure 2A). This shows substantial family-level variation in embryonic heat tolerance, which may reflect genetic or maternal effects. Beyond these shared patterns and the narrow lethal window, populations differed slightly in several aspects of the injury-accumulation process, detailed below. These overall trends were confirmed using a frequentist approach (Appendix S3; Table S2), although this approach cannot incorporate handling baseline mortality.

**Figure 2.**
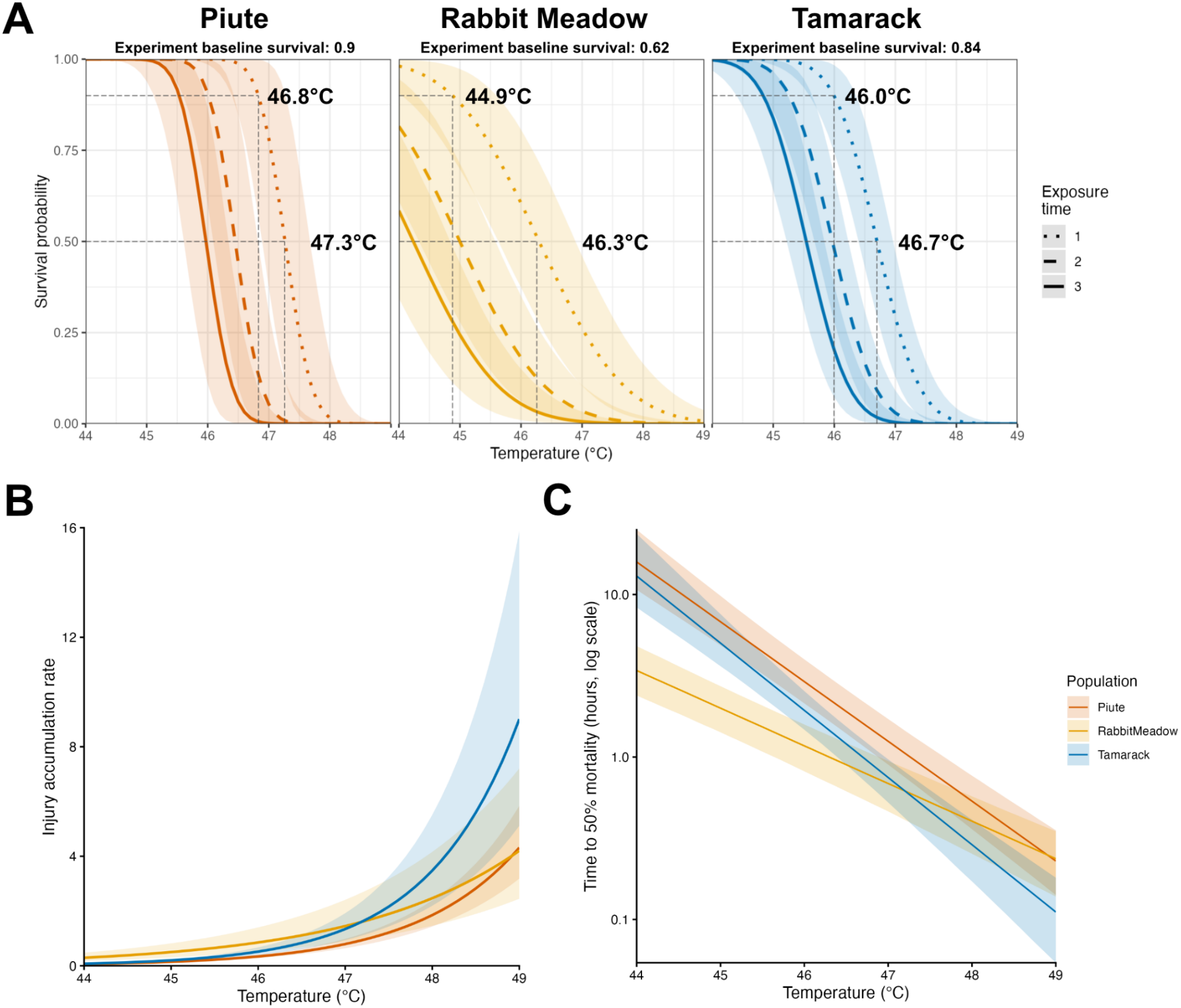
Embryonic heat tolerance in three populations of *Euphydryas editha*, estimated with a Bayesian thermal injury accumulation model. (A) Fitted probability that an egg survives heat exposure, across temperatures, for 1 h (dotted), 2 h (dashed) and 3 h (solid) exposures in Piute (orange), Rabbit Meadow (yellow) and Tamarack (blue). Curves show the portion of survival that relates to heat stress alone, rescaled to account for population-specific baseline mortality as estimated from unheated controls (baseline survival values are shown above each panel). Grey dashed lines mark the temperatures at which 90% and 50% of eggs survive a 1 h exposure. (B) Rate of thermal injury accumulation (h⁻¹) as a function of temperature. (C) Thermal death time curves showing predicted time to 50% mortality (h, log scale) as a function of temperature. Lines show posterior medians and shaded bands show 95% credible intervals.

**Figure 3.**
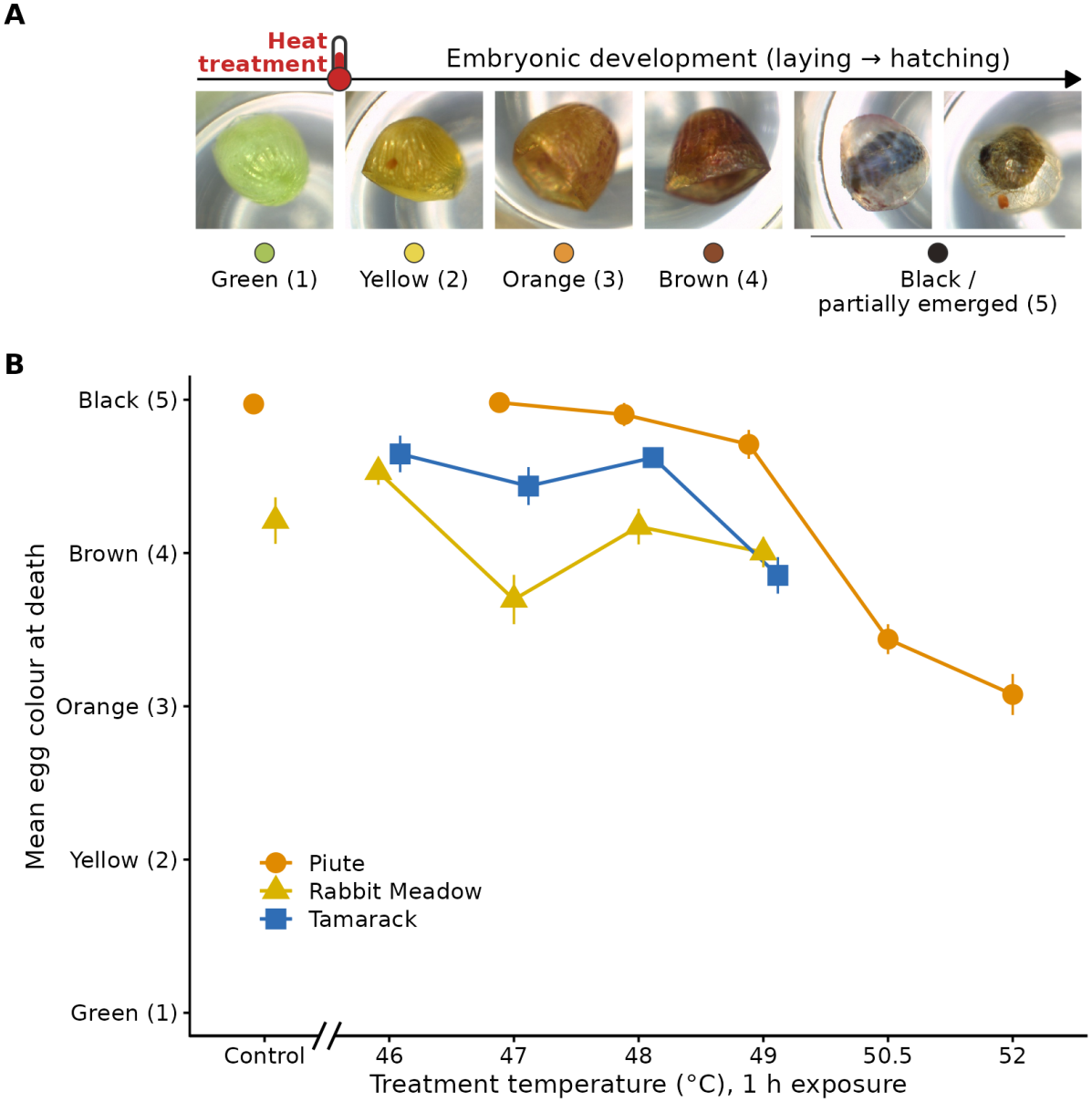
Developmental stage reached by embryos that died before hatching. (A) Egg colour changes during embryonic development from green shortly after laying through yellow, orange and brown to black shortly before hatching. Heat treatment was applied to eggs early in development (green-yellow) (B) Mean colour stage of unhatched eggs in unheated controls and after 1 h exposure to each treatment temperature. Points show means and bars show ±1 SE across eggs. Tamarack controls are not shown because only three unhatched control eggs were photographed.

#### Survival is repeatable within clutches rather than mothers, and not specifically under heat

Survival was highly repeatable among eggs from the same clutch. In a model restricted to unheated controls and 1 h exposures at 46–48 °C, repeatability (the proportion of variance in survival shared by eggs of the same mother and clutch, on the latent scale) was 0.46– 0.67, and it was as high in unheated controls (0.57) as after heat exposure. Little of it could be attributed to mother identity: repeatability among mothers was low and uncertain at every temperature (posterior medians 0.04–0.12, 95% HPD intervals from 0.00 to between 0.26 and 0.54), partly because over half of mothers (35 of 63) contributed a single clutch, which leaves mother and clutch effects difficult to separate. Most of the repeatability instead lay among clutches of the same mother (0.36–0.56 after heat), and was already present in unheated controls (0.45). Clutches that survived well as controls also survived heat better (r = 0.54–0.71), and survival was similarly correlated among the heat treatments (r = 0.71–0.74), whereas mother-level correlations could not be estimated reliably. The variation among clutches therefore largely reflects general egg viability, whether through maternal provisioning or handling, rather than heat tolerance specifically.

#### Life history and thermal injury accumulation differ between populations

Egg and clutch traits differed among populations in line with previous studies (McBride and Singer 2010; Singer and McBride 2010); Figure S5). Piute laid the heaviest eggs and Rabbit Meadow the lightest, and the two *Pedicularis*-feeding populations laid roughly twice as many eggs per clutch as Tamarack. However, egg mass did not predict survival under heat exposure (GLMM, p = 0.96) and was therefore excluded from the injury accumulation model. Rabbit Meadow eggs were also more fragile in the lab: handling mortality in unheated controls was 38%, compared with 10% in Piute and 16% in Tamarack. Baseline survival in the lab was credibly lower in Rabbit Meadow than in Piute (Table S1), which contrasts with natural clutches reaching close to 100% survival in all populations.

Rabbit Meadow also stood out in how heat injury accumulated (Figure 2B–C; Table S1). At the lowest treatment temperature (44 °C), Rabbit Meadow eggs accumulated injury faster than eggs from either other population, independently of their lower baseline survival. Rabbit Meadow also had a shallower thermal death time slope than both Piute and Tamarack (all Holm-adjusted p ≤ 0.001), so mortality rose more gradually as temperatures increased further. As a consequence, Rabbit Meadow eggs were the most sensitive to mild heat but had a tolerance to higher heat similar to, or even exceeding, the other populations yet without the lowest lethal limit; it was the only population with eggs surviving after 1 h at 49 °C. Rabbit Meadow mothers also differed from each other roughly 2.8x more than Piute or Tamarack mothers (SD = 0.48 vs. 0.17 for both), though this result should be interpreted cautiously, as Rabbit Meadow also has the lowest baseline (non-heat) survival, which the design cannot fully disentangle from heat-specific sensitivity. By contrast, Piute and Tamarack did not differ markedly credibly between each other in any of the parameter estimates.

#### Most embryos continue developing after heat exposure, except at extreme heat treatments

Unhatched eggs were photographed after the experiment, and egg colour was used as an indicator of how far each embryo had developed before it died (Figure 3, Figure S4). Most eggs that died following a 1 h treatment at 47–49 °C had darkened to brown or black as the larvae developed inside. Their mean colour stage was similar to that of unheated control eggs that died. This suggests that heat exposure in this range did not kill embryos straight away and that they kept developing for some time before failing. Only at the most extreme temperatures (50.5–52 °C, tested in Piute only) did most dead eggs remain green, yellow or orange. Together, these patterns suggest that within the range where survival collapses, embryos are not killed straight away. Instead they continue to develop, and possibly to repair heat injury, before eventually dying.

### Sublethal effects: survivors suffer hidden costs

#### Egg development time

Embryos that survived heat exposure took longer to hatch. Across all populations, heat-treated embryos developed more slowly than controls (Figure 4A, Gamma GLMM, log link: treated coefficient = 0.210, SE = 0.0135, z = 15.60, p < 0.0001), corresponding to a 1.23-fold increase in development time (95% CI: 1.20–1.27). In Piute, development took on average 27 hours longer after heat treatment (117 h control vs. 144 h treated), far exceeding the 1– 3 h of the exposure itself. The developmental delay was significantly smaller for Rabbit Meadow than for Piute (treatment × population interaction, p = 0.0091), and did not differ between Tamarack and Piute (p = 0.753).

**Figure 4.**
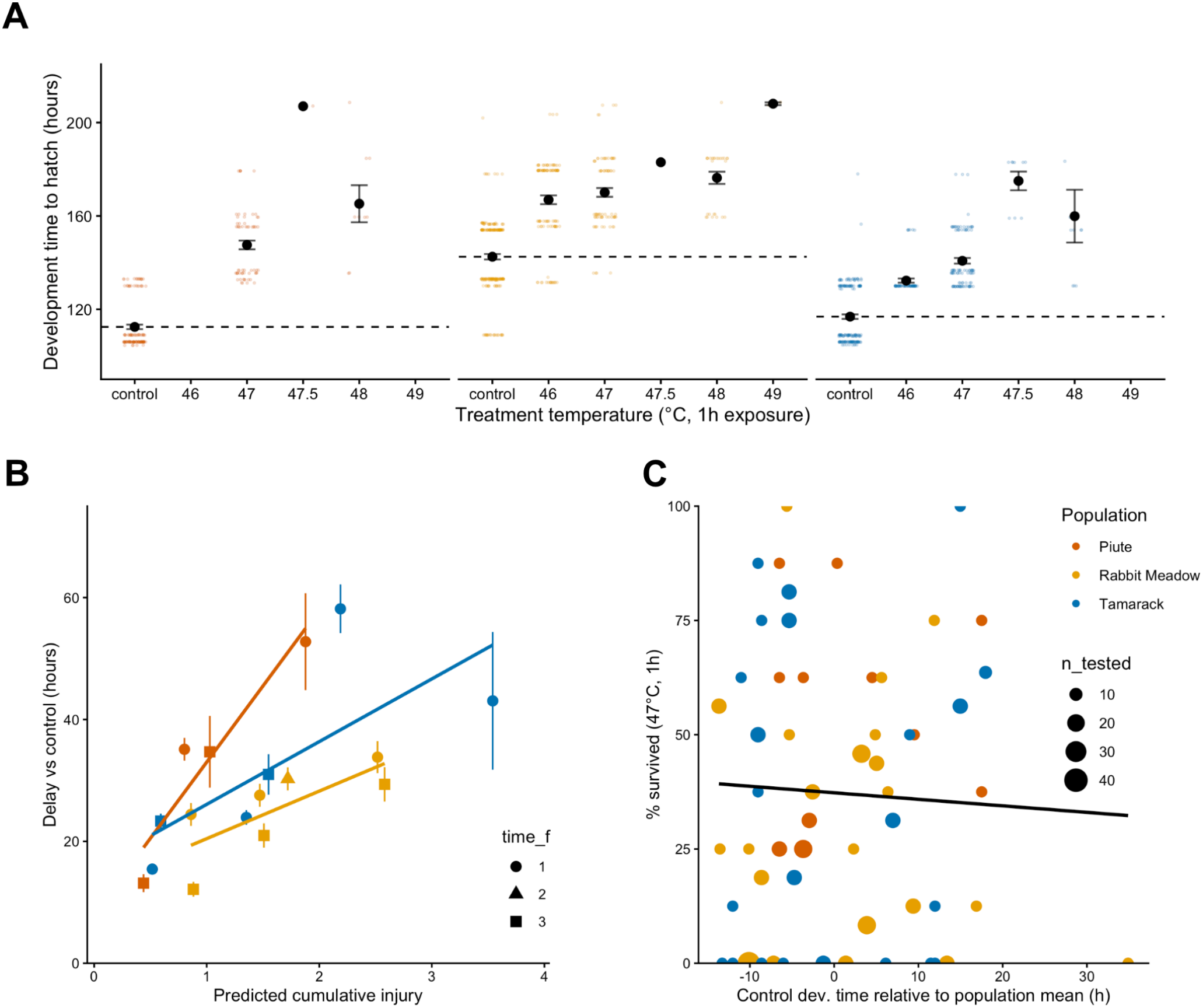
Heat exposure slows embryonic development and reduces hatching success in *Euphydryas editha* eggs from three populations. (A) Embryonic development time (hours from removal from 4 °C to hatching) of surviving eggs after 1h heat exposure. Filled circles show means ± [SE]. Crosses show individual eggs. (B) Developmental delay in heat-treated eggs relative to the control, compared to the cumulative injury predicted from the main Bayesian TDT framework. Points are coloured by population as in (A). (C) Percentage survival per clutch for eggs subjected to 47°C for one hour, compared to the mean development time of controls from the same clutch relative to the population.

The developmental delay increased steadily with treatment temperature, whereas exposure duration had a smaller, non-linear effect (Figure 4A–B). In a model fitting treatment temperatures and exposure duration separately, development time increased by about 13% per 1 °C (Gamma GLMM, log link: ratio = 1.13, SE = 0.01, z = 14.4, p < 0.0001) holding population, exposure duration, and mass constant. Longer exposures also delayed development relative to 1 h, but the delay did not increase further from 2 to 3 h (2 h: ratio = 1.11, SE = 0.018, z = 6.45, p < 0.0001; 3 h: ratio = 1.09, SE = 0.012, z = 6.45, p < 0.0001). Consistent with temperature rather than cumulative dose driving the delay, eggs exposed for 3 h at a lower temperature typically developed faster than eggs exposed for 1 h at a higher temperature with a similar predicted cumulative injury (Figure 4B). For example, Rabbit Meadow eggs exposed to 45°C for 3 hours developed faster than eggs exposed to 47°C for 1 hour (linear contrast of fitted values, ratio = 1.03, SE = 0.0088, z = 3.03, p = 0.0025).

Mean egg mass had no effect on development time in either model (additive model: ratio = 1.00, SE = 0.0122, z = 0.182, p = 0.856). Repeatability of development time was analysed in the same way as the main survival model, but is difficult to estimate accurately. Mother and clutch together explained up to 98% (Adjusted ICC) of the variance in time to hatch. These estimates are probably inflated by how often hatching was recorded. Eggs were checked every few hours, but hatching within a clutch is largely synchronous. Larvae that hatched an hour or two apart could therefore be recorded with the same time to hatch.

Because development time is highly repeatable within clutches of the same family, the longer development of heat-treated eggs could arise from selective survival rather than from a cost of heat exposure. If mothers whose embryos develop slowly also produced more heat-tolerant eggs, heat treatment would leave a sample of survivors enriched for slow developers. We found no evidence for this. Among mothers, survival after 1 h at 47 °C was not associated with the development time of that mother’s control eggs, measured relative to the population mean (Figure 4C; t = 0.088, p = 0.93, R² < 0.01). The developmental delay seen in heat-treated eggs therefore likely reflects a direct cost of heat exposure.

#### Larval growth

Heat exposure during embryonic development also affected larval growth, but only temporarily. About 65 days after hatching (range 60–70 days), when some larvae had already entered diapause, larvae from hotter egg treatments were lighter in Rabbit Meadow (β = −0.00084 g/°C, t = −2.58, p = 0.025) and Tamarack (β = −0.0013 g/°C, t = −3.29, p = 0.007). Larval mass did not change with temperature in Piute (β = −0.000013 g/°C, t = −0.033, p = 0.98). Larval mass also differed among populations (F₆,₁₁ = 10.9, p = 0.0004, adjusted R² = 0.78). A model comparing pooled heat-treated larvae against control larvae found no overall effect of treatment (β = −0.0016, t = −1.46, p = 0.16), probably because mass varied widely among control larvae (adjusted R² = 0.1).

By about 90 days after hatching, when all larvae had entered diapause, these differences had disappeared. Larval mass no longer depended on egg treatment temperature (β = 0.00099, t = 0.89, p = 0.40) or exposure duration (β = 0.00066, t = 0.36, p = 0.73), nor did it differ between heat-treated and control larvae (t = −1.60, p = 0.12). Larvae from heat-exposed eggs therefore appear to reach a similar mass before diapause, but their growth seems to be slowed down. We could not test this directly, because it was not possible to record when individual larvae entered diapause.

## Discussion

Upper thermal limits are commonly studied as a single critical or lethal temperature, although heat tolerance is known to depend on the duration as well as the intensity of exposure (Rezende et al. 2014; Jørgensen et al. 2019). Far less is known about the costs of doses that fall below the lethal limit, particularly in earlier life stages, like embryos. By exposing more than 4,500 *Euphydryas editha* eggs to a range of temperatures and durations, we show that embryonic survival is determined by thermal dose and collapses within a narrow window in all three populations, with half of embryos killed by one hour at 46.3–47.3 °C. Those that survived hatched on average 23% later than unheated controls (+27h). Together, these results show that survival comes at a cost in the form of prolonged development, which may reflect cellular maintenance and repair following heat injury. Longer development may in turn expose embryos to further heat, creating a positive feedback loop between cellular injury and developmental delay that could intensify as heat extremes become more frequent.

The lethal limits of *E. editha* embryos followed the dose dependence described for other ectotherm life stages (Rezende et al. 2014; Jørgensen et al. 2021). The rate of injury accumulation increased exponentially with temperature, such that the time required to kill half of embryos fell approximately 2-fold with each 1 °C increase, and survival declined from near baseline to almost zero within a few degrees for a given exposure duration. The thermal death time parameters estimated here allow predictions across acute exposures of different temperatures and durations, which a single lethal temperature cannot provide. They do not necessarily extend to milder and more prolonged heat, below the critical temperature at which net injury begins to accumulate (Jørgensen et al. 2021; Ørsted et al. 2022). The dose dependence of mortality is relevant in the field, as injury began to accumulate at 44–45 °C in our assays. Shaded air 5 cm above the ground reached 44 °C on four out of 21 days measured at Rabbit Meadow (Figure S6), and egg microclimates in exposed positions regularly exceed 45 °C (Bennett et al. 2015; Singer & Parmesan, in review). Eggs laid close to the ground face potentially lethal temperatures, and are consequently likely to accumulate injury on hot days even when temperatures remain below those that kill embryos within an hour. Our estimates derive from constant exposures applied without gradual warming, and do not account for hardening or water loss, which may modify tolerance under natural conditions (Ørsted et al. 2026). Nonetheless, our results indicate that embryos in the field are likely to regularly receive heat doses that injure them without being lethal.

Such sublethal doses had measurable consequences in our experiment, as surviving embryos developed more slowly. Heat-treated embryos took 23% longer to hatch than unheated controls, equivalent to approximately one day delay in Piute, although the exposures themselves lasted only one to three hours. Development was therefore slowed well beyond the exposure itself, rather than paused for its duration as in *Plutella xylostella* (Xing et al. 2014). Such delays have rarely been quantified across a range of doses, although in black soldier fly larvae, developmental delay scaled with the fraction of the lethal dose received, whether that dose was delivered by moderate or intense heat (Schow-Madsen et al. 2025). Our mortality model treats temperature and duration as interchangeable components of a single accumulated dose, such that equal injury can be reached by either a hotter, shorter or cooler, longer exposure. Under such a dose relationship, both hotter and longer exposures should lengthen the developmental delay in *E. editha* embryos. Hotter exposures did, adding about 13% to development time for each 1 °C. Longer exposures did not do so consistently, as embryos heated for three hours were delayed no more than those heated for two. This suggests that, unlike mortality, developmental delay is not a simple function of cumulative thermal dose. Instead, it may be driven by temperature directly, triggered early in exposure rather than accumulating progressively with its duration.

Developmental delay may reflect a trade-off between recovery from heat injury and development, in which embryos that invest in repair improve their chance of surviving the dose received but hatch later as a result. In adult *Drosophila suzukii*, injury and repair act as antagonistic processes, with injury accumulating at stressful temperatures and repair proceeding only at permissive ones (Ørsted et al. 2026). This antagonism has not been examined in embryos or in Lepidoptera, and its extension to sublethal traits such as development time has been identified as a priority (Ørsted et al. 2026). Embryos in our experiment were returned to 20°C after exposure, a temperature at which repair would be expected to proceed. If repair draws on the same resources or cellular machinery as development, embryos recovering from injury would develop more slowly until repair is complete, and more severe injury would impose a longer delay. This interpretation is consistent with the pattern in black soldier fly larvae, in which growth was reduced immediately after heat exposure and recovered over the following days (Schow-Madsen et al. 2025). Alternatively, heat may cause lasting damage that reduces developmental rate throughout the remainder of embryogenesis, without any allocation to repair. Our data cannot separate these explanations within the egg stage, as most embryos killed at 47–49 °C continued to develop for some time before failing, which is compatible with either incomplete repair or accumulating damage. Holometabolous life cycles are thought to allow recovery in one stage from stress experienced in another (Sales et al. 2021), but here the cost of embryonic heat exposure continued after hatching, and treated larvae took longer to reach their normal mass.

The cost of the trade-off between recovery and development is likely to be far greater in the field than our experiment suggests. Slower development prolongs the vulnerable egg stage and with it the exposure to further lethal or sublethal heat. In our laboratory assays, embryos received a single exposure and then recovered at a constant 20°C, close to the 22°C at which repair is fastest in *D. suzukii* (Ørsted et al. 2026). Under these conditions, fly development lasted approximately five days and heat exposure added an extra day (Ørsted et al. 2026). Conditions at Rabbit Meadow offer far less opportunity for recovery. Although the permissible temperature range for injury repair may differ between these two species, both the days and the nights fall outside the range in which repair proceeds in *D. suzukii*, where it ceased at 30 °C and was slow at 10 °C (Ørsted et al. 2026). Shaded air 5 cm above the ground exceeded 30 °C for a median of 7.5 h every day and fell to a median of 11 °C at night (Figure S6). Cold nights are unlikely to permit recovery either, as embryonic development is effectively arrested at 8 °C (Appendix S1), leaving a median of only 7.5 h per day between 15 and 28 °C. If embryonic repair is restricted to a similar range, recovery that took one day in the laboratory would be spread over several days in the field. Each of those days brings a further temperature peak, and because heat injury is additive unless repaired (Jørgensen et al. 2021; Ørsted et al. 2026), sublethal doses could accumulate towards a lethal total. Developmental delay and heat injury may therefore reinforce one another under natural thermal regimes.

Whether embryonic heat tolerance can evolve fast enough to keep pace with warming is uncertain. Upper thermal limits vary little among populations and species of terrestrial ectotherms and often show low heritability, suggesting that they are evolutionarily constrained (Hoffmann et al. 2013; Araújo et al. 2013; Kristensen et al. 2015). Our results fit this view. Lethal limits fell within 1 °C across three populations, repeatability among mothers, an upper bound on heritability, was low, and variation among clutches was as strong without heat as with it. Behaviour, in contrast, evolves rapidly in *E. editha* (Singer and Parmesan 1993; McBride and Singer 2010; Singer and Parmesan 2018). Laying close to the ground speeds development (McBride and Singer 2010) and protects eggs from deer, which graze the tops of over 40% of *Pedicularis* plants (Bennett et al. 2015). The recent upward shift in egg height at Piute and Rabbit Meadow (Singer and Parmesan, in review) may therefore buffer eggs from heat at the cost of these benefits, and weaken selection on embryonic tolerance (Huey et al. 2003). Earlier oviposition offers little alternative, because most populations already break diapause as early as conditions allow (Bennett et al. 2015). Once behavioural buffering reaches its limits, persistence may depend on embryonic tolerance, for which we found little evidence of heritable variation.

Overall, our results show that the effects of heat on embryos extend beyond mortality. In *E. editha* embryos, survival depended on thermal dose, and survivors hatched later, consistent with a trade-off between repairing heat injury and development. By prolonging the egg stage, this delay further exposes embryos to heat, which may create a feedback in which injury and delay reinforce one another. Such a trade-off may be widespread among immobile life stages, which cannot avoid heat and must instead recover from it, and its cost is likely to grow as heatwaves become more frequent. Predictions of vulnerability based on lethal limits may therefore underestimate the impact of warming on the life stages least able to escape it. Such predictions also require temperatures measured at the microclimatic scale that embryos experience. Forecasting which populations persist will further depend on sublethal delays, recovery between exposures, and the parental behaviours that determine where and when offspring develop.

## Acknowledgments

We thank Max Elmford, Elias ElJabri, and, Zac MacDonald, and Dennis Ray for help with field collections and lab work. We thank the research engineer team at the Department of Ecology and Genetics (Uppsala University) for their support.

## Author contributions

Conceptualization: G.M.-K., E.P., D.B., L.v.S. Field collections: E.P., V.M., T.P.O., J.O.W.,. Laboratory work: T.P.O., E.P. Formal analysis and visualisation: E.P., L.v.S., D.B., G.M.-K. Supervision: G.M.-K., E.P. Funding acquisition: G.M.-K. and E.P. Writing, original draft: E.P., G.M.-K. Writing, review and editing: all authors.

## Data and materials availability

Code for all analyses is available at [GitHub URL TBC] and archived at Zenodo (DOI TBC).

