## Supplementary Information for "Eggs surviving heat stress carry developmental costs in an insect facing near-lethal microclimates"

#### Supplementary figures

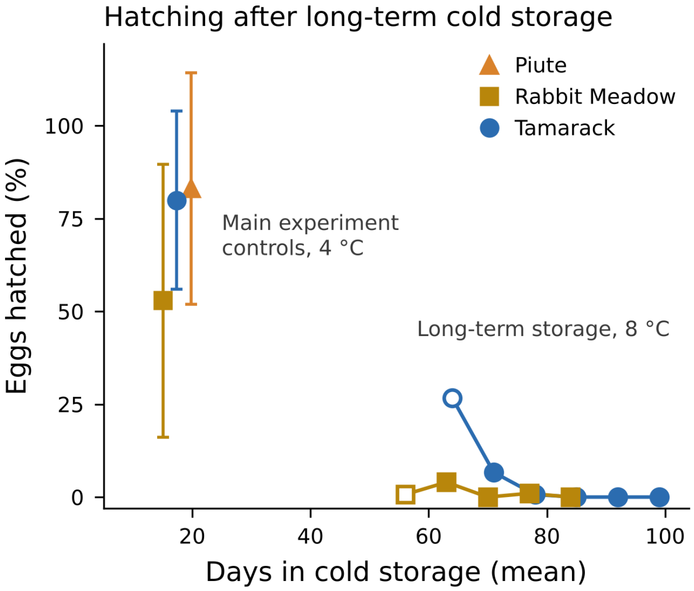


**Figure S1.** Hatching of E. editha eggs after cold storage. Points on the left show unheated control eggs from the main experiment (2026), stored at 4 °C before removal, as the mean ± SD across families (Piute 10, Rabbit Meadow 25, Tamarack 24 families). Points on the right show eggs from 2025 stored at approximately 8 °C and moved to approximately 21 °C in weekly batches of approximately 85–150 eggs per population. For the long-term storage, days in cold storage are counted from the mean collection date of each population's mothers, and therefore slightly overestimate storage time. Open symbols mark minimum counts, because the first batch of each population was placed on host plants and not all hatchlings could be recovered. Piute (orange triangles), Rabbit Meadow (yellow squares), Tamarack (blue circles).

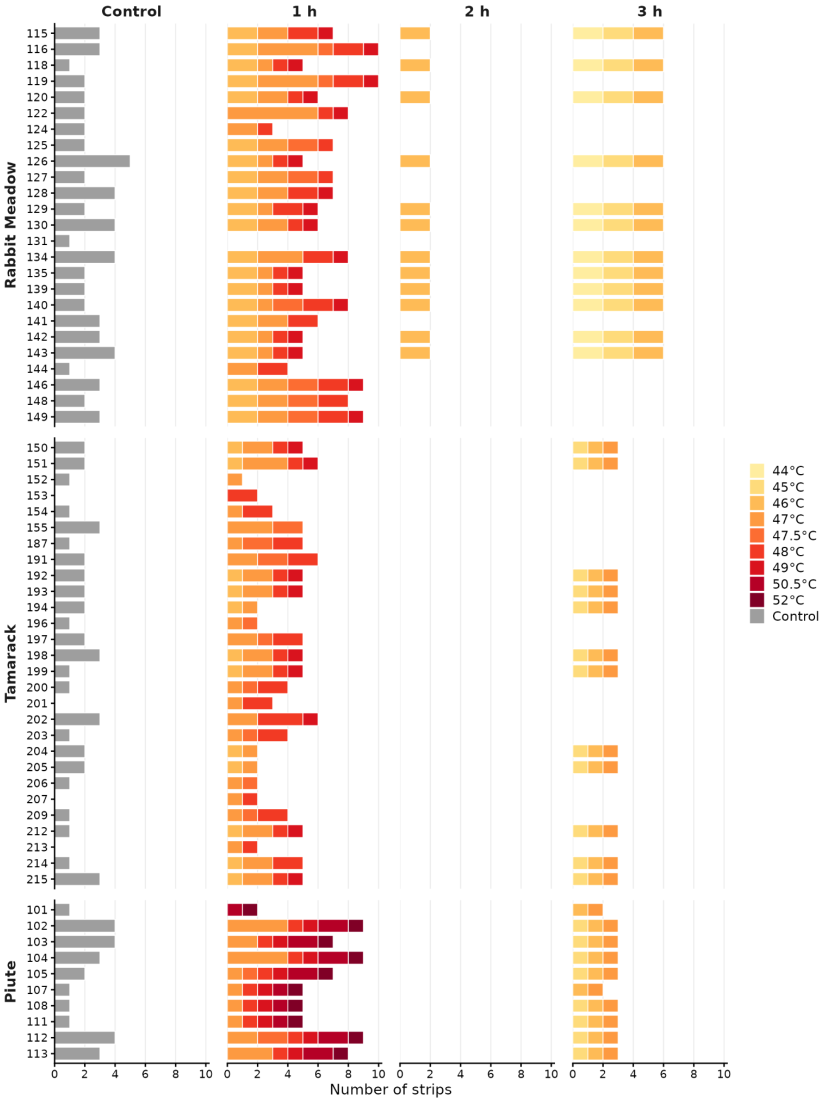


**Figure S2.** Allocation of eggs to heat treatments for each mother. Each row is one mother (family), grouped by population (Rabbit Meadow, Tamarack, Piute) and labelled by family ID. Panels show unheated controls and 1, 2 and 3 h exposures, all on the same horizontal scale. Bars show the number of 8-well PCR strips (up to eight eggs each, from the same mother and clutch) assigned to each temperature, coloured from 44 °C (pale yellow) to 52 °C (dark red). Grey bars in the control panel show unheated control strips for that mother. Treatments were assigned to maximise intermediate survival, so temperature ranges differ among populations, with 50.5 °C and 52 °C applied only to Piute and 2 h exposures only to Rabbit Meadow. Strips from the pilot temperature gradient are not shown.

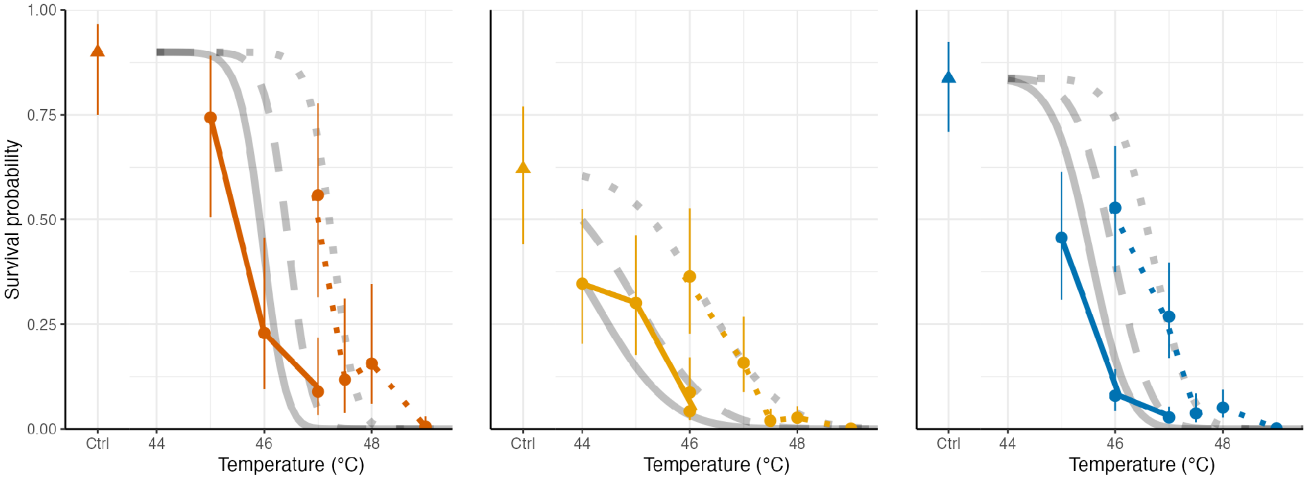


**Figure S3** Egg survival against treatment temperature in Piute (orange), Rabbit Meadow (yellow) and Tamarack (blue). Coloured points show fitted values from binomial GLMM analysis, including temperature as a factor, with lower and upper confidence intervals joined by exposure time; The triangles on the left show survival in the unheated controls. Grey curves show fitted survival based on the Bayesian model.

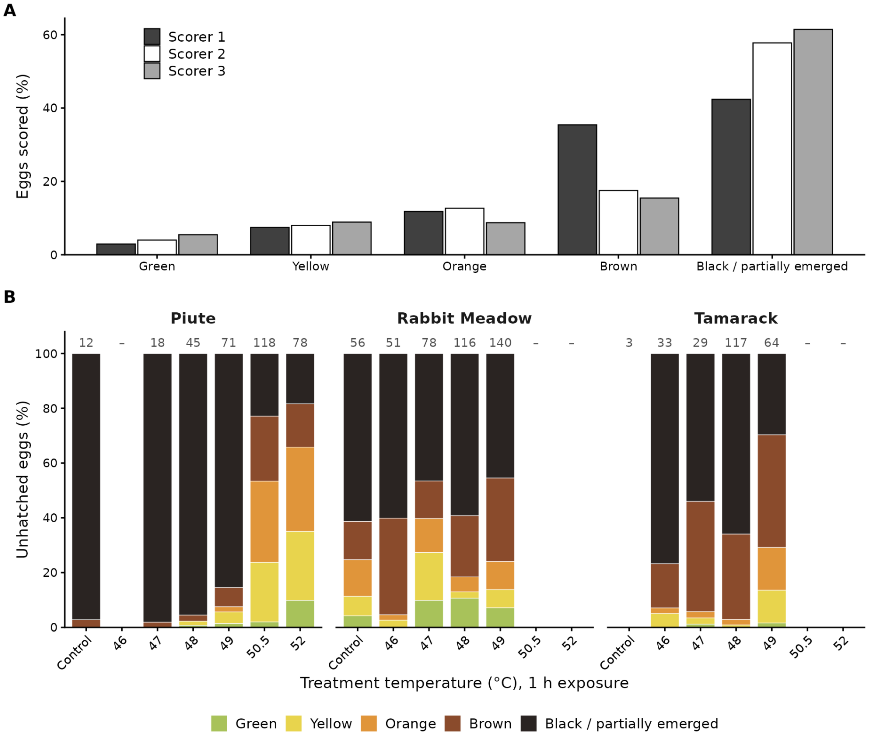


**Figure S4.** Colour scoring of Euphydryas editha eggs that died before hatching. (A) Percentage of eggs assigned to each colour category by each of three scorers who worked independently. All three scorers assigned the same category to 53.8% of 1,186 eggs, at least two agreed on 98.3%, and the three scores spanned no more than one developmental stage for 98.0%. Twelve eggs scored as unclear by at least one scorer were excluded from these statistics. (B) Percentage of unhatched eggs in each colour category for each population in unheated controls and after 1 h exposure to each treatment temperature. Each egg contributes equally to each category it was assigned by the three scorers. Numbers above bars give the number of unhatched eggs photographed. Tamarack controls are not shown because only three unhatched control eggs were photographed, and dashes mark treatments with no photographed eggs. Temperatures of 50.5 and 52 °C were tested in Piute only.

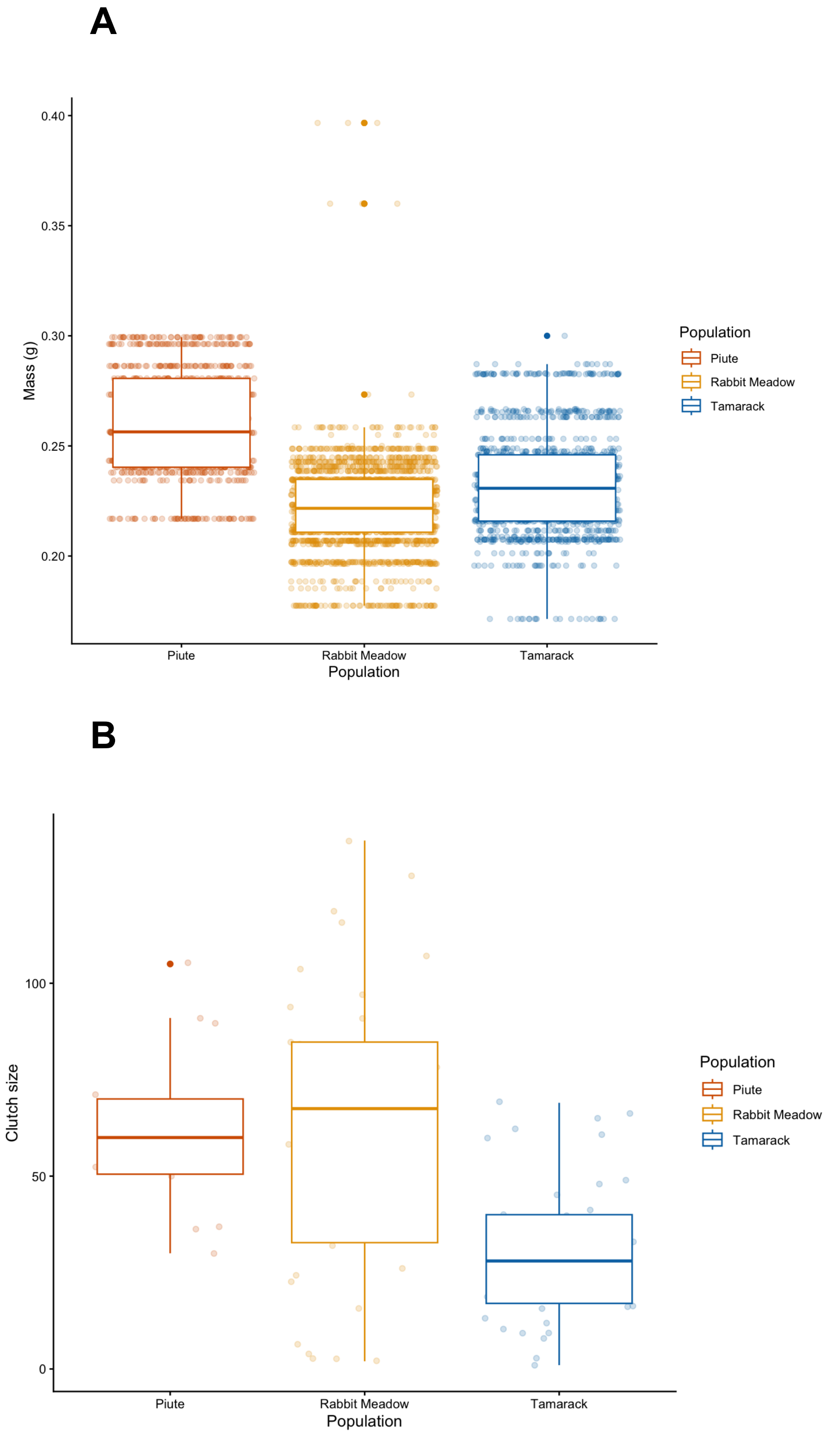


**Figure S5.** Boxplots show median, interquartile range, and whiskers (1.5×IQR) of egg mass (A) and clutch size (B) for Piute, Rabbit Meadow, and Tamarack, with individual egg masses / clutch sizes overlaid as jittered points. Piute eggs were heaviest on average, followed by Tamarack and then Rabbit Meadow; Whilst Rabbit Meadow and Piute produce larger clutches on average than Tamarack

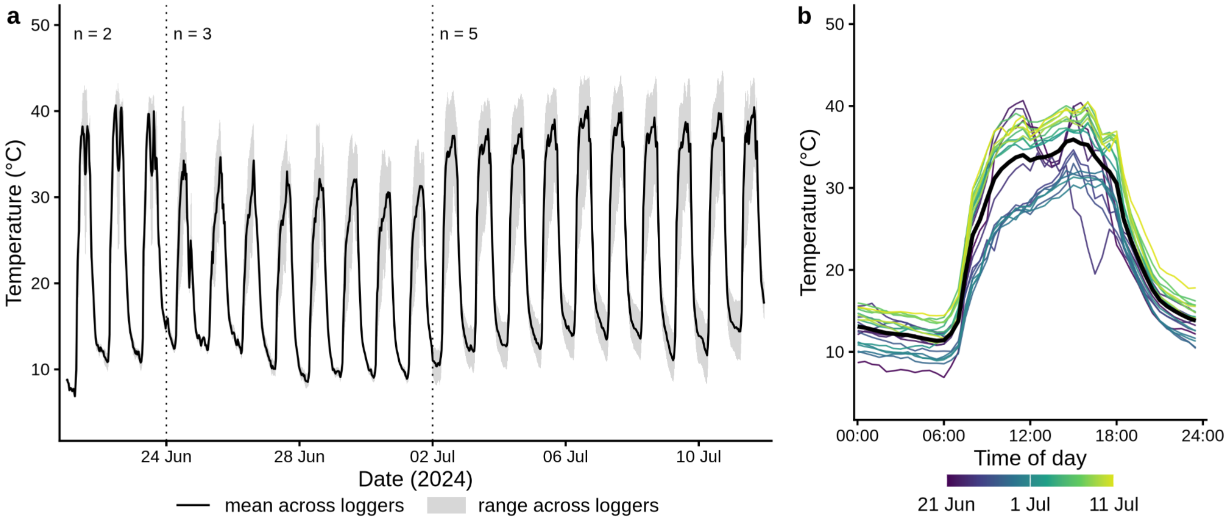


**Figure S6.** Near-ground air temperature at Rabbit Meadow during the 2024 field season. Five HOBO Pendant temperature loggers were placed next to Pedicularis host plants, approximately 5 cm above the ground, and each was covered by a white plastic cup with holes, which shaded the sensor from direct sunlight while letting air circulate, following Montejo-Kovacevich et al. (2020). Loggers recorded temperature every 30 minutes. Deployment was staggered, so that two loggers were recording from 21 June, three from 24 June and five from 2 to 11 July 2024 (n and dotted vertical lines in a). Only complete calendar days are shown and all times are California local time (GMT-7). (a) Temperature at each 30-minute reading averaged across loggers (black line), with the grey band spanning the coolest and the warmest logger at that reading. (b) The same across-logger means plotted against time of day, with one line per day coloured by date and the mean across the 21 days in black.

### Supplementary Tables

**Table S1. Parameter estimates from the Bayesian thermal injury accumulation model of egg survival.** The model was fitted in brms with population-specific parameters. Temperature was centred on 44 °C. Clutch nested within mother was included as a random effect. blin is baseline viability on the logit scale (the probability of surviving without heat stress, 90%, 62% and 84% for Piute, Rabbit Meadow and Tamarack). inter is the [log] rate of injury accumulation at 44 °C. slope is the increase in the [log] injury rate per 1 °C, so that exp(slope) gives the fold change in the time to 50% mortality per 1 °C (2.3×, 1.7× and 2.6×). logsig is the [log standard deviation of tolerance among eggs, which sets how steeply survival declines]. All Rhat values are at or below 1.01. (A) Population-level estimates. Posterior means, standard errors and 95% credible intervals. (B) Pairwise contrasts between populations. Posterior differences with 95% credible intervals, and p-values [derived from the posterior], with Holm adjustment for multiple comparisons. (C) Random-effect standard deviations. Mother-level standard deviations for each parameter and population, and the clutch-level standard deviation of inter.

**(A) Regression coefficients (population-level)**

| Parameter | Population | Estimate | Est.Error | 95% CI | Rhat |
|---|---|---|---|---|---|
| blin | Piute | 2.20 | 0.58 | [1.08, 3.37] | 1.00 |
| blin | Rabbit Meadow | 0.49 | 0.38 | [−0.24, 1.24] | 1.00 |
| blin | Tamarack | 1.63 | 0.40 | [0.86, 2.44] | 1.00 |
| inter | Piute | −2.77 | 0.21 | [−3.22, −2.37] | 1.00 |
| inter | Rabbit Meadow | −1.22 | 0.18 | [−1.57, −0.87] | 1.00 |
| inter | Tamarack | −2.59 | 0.26 | [−3.16, −2.12] | 1.00 |
| slope | Piute | 0.85 | 0.06 | [0.73, 0.98] | 1.00 |
| slope | Rabbit Meadow | 0.54 | 0.05 | [0.46, 0.64] | 1.00 |
| slope | Tamarack | 0.96 | 0.10 | [0.79, 1.18] | 1.00 |
| logsig | Piute | −1.26 | 0.24 | [−1.76, −0.81] | 1.00 |
| logsig | Rabbit Meadow | −0.54 | 0.15 | [−0.82, −0.24] | 1.00 |
| logsig | Tamarack | −0.65 | 0.18 | [−1.03, −0.32] | 1.00 |

**(B) Pairwise population contrasts (Holm-adjusted)**

| Parameter | Contrast | Estimate | 95% CI | p_raw | p_holm |
|---|---|---|---|---|---|
| blin | Piute − Rabbit Meadow | 1.70 | [0.38, 3.08] | 0.0118 | 0.083 |

| | | | | | |
|---|---|---|---|---|---|
| blin | Piute − Tamarack | 0.56 | [−0.81, 1.94] | 0.412 | 1.000 |
| blin | Rabbit Meadow − Tamarack | −1.14 | [−2.23, −0.09] | 0.0345 | 0.207 |
| inter | Piute − Rabbit Meadow | −1.55 | [−2.11, −1.01] | <0.001 | <0.001 |
| inter | Piute − Tamarack | −0.19 | [−0.82, 0.50] | 0.566 | 1.000 |
| inter | Rabbit Meadow − Tamarack | 1.36 | [0.77, 2.04] | <0.001 | <0.001 |
| slope | Piute − Rabbit Meadow | 0.31 | [0.16, 0.47] | <0.001 | 0.006 |
| slope | Piute − Tamarack | −0.11 | [−0.36, 0.10] | 0.334 | 1.000 |
| slope | Rabbit Meadow − Tamarack | −0.43 | [−0.66, −0.23] | <0.001 | <0.001 |
| logsig | Piute − Rabbit Meadow | −0.72 | [−1.31, −0.20] | 0.0087 | 0.069 |
| logsig | Piute − Tamarack | −0.61 | [−1.21, −0.04] | 0.0395 | 0.207 |
| logsig | Rabbit Meadow − Tamarack | 0.12 | [−0.32, 0.56] | 0.602 | 1.000 |

##### (C) Random-effect variance components

| Group | Parameter | Estimate (SD) | Est.Error | 95% CI | Rhat |
|---|---|---|---|---|---|
| mother | sd(blin_Intercept) | 1.59 | 0.25 | [1.17, 2.13] | 1.00 |
| mother | sd(inter_Intercept: Piute) | 0.17 | 0.14 | [0.01, 0.51] | 1.00 |
| mother | sd(inter_Intercept: Rabbit Meadow) | 0.48 | 0.21 | [0.07, 0.92] | 1.00 |
| mother | sd(inter_Intercept: Tamarack) | 0.17 | 0.13 | [0.01, 0.49] | 1.00 |
| mother | sd(slope_Intercept: Piute) | 0.06 | 0.05 | [0.00, 0.18] | 1.00 |
| mother | sd(slope_Intercept: Rabbit Meadow) | 0.05 | 0.04 | [0.00, 0.15] | 1.00 |
| mother | sd(slope_Intercept: Tamarack) | 0.11 | 0.06 | [0.01, 0.26] | 1.01 |
| mother | sd(logsig_Intercept: Piute) | 0.33 | 0.27 | [0.01, 0.99] | 1.00 |
| mother | sd(logsig_Intercept: Rabbit Meadow) | 0.22 | 0.15 | [0.01, 0.56] | 1.00 |
| mother | sd(logsig_Intercept: Tamarack) | 0.27 | 0.20 | [0.01, 0.77] | 1.00 |
| clutchID | sd(inter_Intercept) | 0.41 | 0.08 | [0.27, 0.59] | 1.00 |

**Table S2. Fixed effects from the binomial GLMM of egg survival (logit link).** The model was fitted in lme4 to viable clutches exposed to 1 h ("short") or 3 h ("long") at temperatures below 50 °C. 2 h exposures were excluded. N = 3,175 eggs from 82 clutches and 57 mothers. Reference levels are Piute and 1 h exposure. Clutch nested within mother was included as a random intercept (clutch variance 1.31, mother variance 0.88). Results are summarised in Appendix S3 and shown in Figure S3.

| Term | Estimate | SE | z | p |
|---|---|---|---|---|
| (Intercept) | 0.43 | 0.49 | 0.88 | 0.381 |
| Temperature | −3.18 | 0.48 | −6.67 | <0.001 |
| Population: Rabbit Meadow | −2.24 | 0.59 | −3.79 | <0.001 |
| Population: Tamarack | −1.70 | 0.58 | −2.93 | 0.003 |
| Duration: long | −5.27 | 0.72 | −7.30 | <0.001 |
| Temperature × Rabbit Meadow | 2.10 | 0.49 | 4.31 | <0.001 |
| Temperature × Tamarack | 0.84 | 0.52 | 1.61 | 0.108 |
| Temperature × Duration (long) | −0.81 | 0.66 | −1.24 | 0.216 |
| Rabbit Meadow × Duration (long) | 2.85 | 0.81 | 3.51 | <0.001 |
| Tamarack × Duration (long) | 2.50 | 0.85 | 2.93 | 0.003 |
| Temperature × Rabbit Meadow × Duration (long) | 0.72 | 0.68 | 1.06 | 0.290 |
| Temperature × Tamarack × Duration (long) | 0.97 | 0.74 | 1.31 | 0.190 |

Random effects: clutch variance = 1.31, mother variance = 0.88 (N = 3,175 eggs, 82 clutches, 57 mothers).

### Appendices

#### Appendix S1. Long-term cold storage of E. editha eggs

To test whether low temperature arrests embryonic development, eggs laid in early June 2025 by females from Tamarack (collected 1 June) and Rabbit Meadow (collected 3–12 June) were transported to Uppsala, pooled by population and stored at approximately 8 °C. From 4 August, batches of approximately 85–150 eggs per population were moved to approximately 21 °C at weekly intervals, and hatching was recorded. No eggs hatched during more than eight weeks of storage, whereas unheated control eggs in the main experiment hatched within five days of being taken out of the fridge (117 h in Piute), after having spent 10–25 days (mean 17 days) at 4 °C. Embryonic development was therefore arrested or greatly slowed in cold storage. Survival declined with the duration of storage, however (Figure S1). Whereas 53–83% of control eggs hatched after a few weeks at 4 °C (family means for Rabbit Meadow, Tamarack and Piute), at least 27% of Tamarack eggs hatched after approximately 64 days at 8 °C, 7% after 71 days, 1% after 78 days and none thereafter. Rabbit Meadow hatching after long-term storage was at most 4%, and none hatched after approximately 84 days. Prolonged cold therefore reduced survival and effectively arrested development, suggesting that repair of heat injury may also be slow during cool field nights.

#### Appendix S2. Pilot study to set treatment temperatures

To identify the upper end of the thermal tolerance range before the main experiment, we ran a pilot study following Doniol-Valcroze et al. (2024). Clutches from two large families were exposed to heat using the gradient function of a Bioer Life ECO thermocycler, which applies a different temperature to each column of a 96-well plate. Eggs were held individually in capped 8-well PCR strips, as in the main experiment. For Rabbit Meadow, two plates of eggs from the same family were used. One was exposed for 3 h to temperatures from 45 °C to 53 °C, and the other for 1 h to temperatures from 48 °C to 56 °C. For Tamarack, one plate was exposed for 1 h to temperatures from 48 °C to 56 °C. With the 48–56 °C gradient, eggs were exposed to 48.0, 49.2, 50.1, 51.2, 52.5, 53.7, 54.6, 55.3 and 56.0 °C. Tamarack eggs were exposed for 1 h to the same nine temperatures between 48.0 and 56.0 °C. Temperatures are set column temperatures as displayed by the thermocycler. One unheated control strip was kept for each clutch at 20C.

No eggs hatched after 1 h at 48 °C or above in either population, or after 3 h at 46.2 °C or above in Rabbit Meadow. After 3 h at 45 °C, five of eight Rabbit Meadow eggs hatched (63%). Control survival was 75% (6 of 8 strips) in Rabbit Meadow and 100% (5 of 5 strips) in Tamarack. Survival therefore fell from moderate to zero between 45 and 48 °C, and treatment temperatures in the main experiment were set to span this range. Eggs killed in this treatment were photographed for use in the development progress colour analysis of eggs.

### Appendix S3. Frequentist approach to confirm overall trends in egg survival model

The statistical significance of overall trends were confirmed using a generalised linear mixed model (GLMM), fitted using the “lme4” package in R (Bates et al., 2015) and applying the “bobyqa” optimisation algorithm. Egg survival (survived/died) was modelled as a function of temperature and exposure time, population, and egg mass (mean-centred and variance-standardized), with clutch nested within mother included as a random intercept. Only eggs treated with 1h or 3h exposure time were included. Exposure time was fitted as a 2-level factor (1 or 3 hours), since a continuous-vs-factor likelihood ratio test indicated a non-linear dose–response ($\chi^2_1 = 5.02$, $p = 0.025$). Only treated eggs were included, and the highest temperatures, tested only in Piute, were excluded. An additional model was fitted treating temperature as a factor, to allow compare fitted values at each exposure combination to be compared separately against the Bayesian TDT curve model (Figure S3). Pairwise population differences were calculated using estimated marginal means, implemented in the "emmeans" package (Lenth and Piaskowski 2017). The variance explained by the model was inferred using pseudo-$R^2$ values, also calculated using the “performance package”.

Survival to hatching was first modeled with a GLMM fit to viable clutches exposed to short and long heat treatments (temperatures $< 50°C$; intermediate duration excluded; $N = 3,175$ eggs from 82 clutches and 57 mothers). Survival declined sharply with increasing temperature in the reference population (Piute: $\beta = -3.18 \pm 0.48$, $z = -6.67$, $p < 0.001$). Both Rabbit Meadow and Tamarack showed lower baseline survival than Piute ($\beta = -2.24 \pm 0.59$, $p < 0.001$; $\beta = -1.70 \pm 0.58$, $p = 0.003$, respectively). The temperature effect was significantly shallower in Rabbit Meadow than in Piute (temperature × population: $\beta = 2.10 \pm 0.49$, $p < 0.001$), while Tamarack did not differ significantly from Piute in temperature sensitivity ($\beta = 0.84 \pm 0.52$, $p = 0.108$). The longest exposure duration was associated with a substantial additional reduction in survival in Piute ($\beta = -5.27 \pm 0.72$, $p < 0.001$), but this penalty was significantly smaller in both Rabbit Meadow ($\beta = 2.85 \pm 0.81$, $p < 0.001$) and Tamarack ($\beta = 2.50 \pm 0.85$, $p = 0.003$). There was no evidence that temperature sensitivity and duration sensitivity interacted within or between populations (all three-way and temperature × duration terms, $p > 0.19$). Random-effect variances indicated substantial clustering of survival outcomes by clutch ($\sigma^2 = 1.31$) and mother ($\sigma^2 = 0.88$), consistent with the nested design.
